# Spike-frequency adaptation is inherent to sodium-based excitability and tied to the energetic cost of spiking

**DOI:** 10.64898/2026.12.04.771473

**Authors:** Liz Weerdmeester, Jan-Hendrik Schleimer, Susanne Schreiber

**Affiliations:** Institute for Theoretical Biology, Department of Biology, Humboldt-Universität zu Berlin, Philippstraße 13, Haus 4, 10115 Berlin, Germany; Bernstein Center for Computational Neuroscience, 10115 Berlin, Germany

**Author notes:** Correspondence: Susanne Schreiber < >.

## Abstract

1

Spike-frequency adaptation shapes sensory coding and gain control and is usually attributed to specialized voltage- or calcium-dependent potassium currents. Yet every sodium-based excitable cell carries both ingredients of adaptation even without such specialization: each spike admits sodium, which accumulates slowly, and its removal by the electrogenic Na^+^/K^+^ pump generates a hyperpolarizing current that feeds back onto firing. We show that this feedback is an adaptation mechanism in its own right and derive closed-form expressions for its strength and timescale from a conductance-based model. Both follow from two interpretable quantities: how much sodium an additional spike admits relative to the synaptic input needed to evoke it, and how fully the pump current reaches firing. Our analysis challenges the prevailing view that the pump is too weak and slow to shape firing: amplified by the slope of the *f*–*I* curve, a small pump current can produce strong adaptation, and mouse layer 5 pyramidal neurons operate in this regime. Adaptation is tied to the energetic cost of spiking, linking two themes usually treated apart: neural computation and metabolism. Evolutionary pressure toward energy-efficient spikes weakens adaptation as a byproduct, whereas suppressing adaptation by other means costs energy. Inverted, the relations allow a spike’s sodium cost and sodium-clearance timescale to be estimated from current-clamp recordings with other adaptation currents blocked. Together, these results establish pump-induced adaptation as an inherent property of sodium-based excitability, more common and substantial than its small current suggests.

**Significance statement:** When stimulated, many neurons respond with an increase in firing rate that is strongest at onset and then partly dampened, a process called spike-frequency adaptation, central to how the brain encodes information. While adaptation is usually credited to dedicated ion channels, we show it also arises unavoidably from the sodium–potassium pump, which restores ionic gradients after each spike, generating a current that dampens firing. Although this current is small, its effect is amplified by how sensitively a neuron responds to input, so it can drive strong adaptation in many cell types. Our work reveals a close relationship between adaptation and metabolic cost: energy-efficient spikes, favored by evolution, weaken adaptation, whereas other ways of suppressing adaptation cost energy.

## 3 Introduction

Spike-frequency adaptation (SFA) — the progressive reduction in firing rate during sustained stimulation — is a ubiquitous feature of electrically excitable cells and is central to sensory coding, gain control, and temporal processing (1–4). Cell-intrinsic SFA is typically attributed to specialized ionic mechanisms, most prominently voltage- or calcium-dependent potassium currents that impose a slow negative feedback on excitability (5–8). In this view, adaptation is a modular feature layered onto otherwise memoryless spiking, its presence and strength set by the expression of specific channels.

Yet the machinery for such a feedback is already present in any sodium-based spiking cell. Every action potential admits sodium, which accumulates as a slow, rate-tracking variable, and its removal by the electrogenic Na^+^/K^+^ pump produces a hyperpolarizing current that feeds back negatively onto excitability (Fig. 1). These are exactly the two ingredients any adaptation mechanism requires — a slow spike-tracking variable and a negative feedback to the membrane — so a sodium-based cell carries this feedback intrinsically, independent of specialized channels and tied directly to its metabolism. In other words, the electrogenic pump is itself a spike-frequency-adaptation mechanism, present in any sodium-based excitable cell. Here we make this quantitative: we derive how strong and how fast that adaptation is from a handful of measurable quantities, tie it directly to the metabolic cost of spiking, and show it to be a more common and substantial contributor to SFA than its small, slow current would suggest.

**Figure 1:**
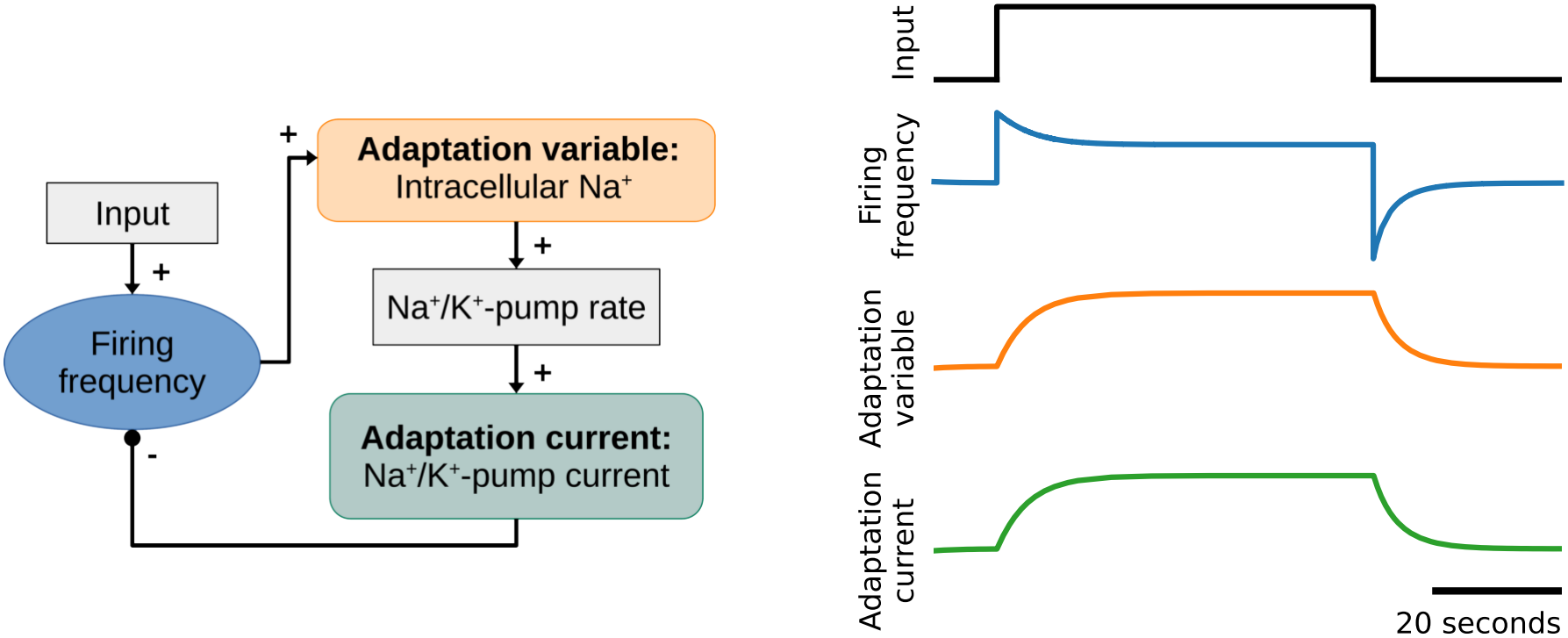
Sodium-based excitable cells exhibit an intrinsic spike-frequency adaptation (SFA) mechanism. (Left) Schematic illustrating the feedback loop underlying adaptation: increased input elevates firing frequency, leading to enhanced intracellular Na^+^ accumulation. This, in turn, increases Na^+^/K^+^ pump activity, generating a hyperpolarizing current that negatively feeds back onto the membrane potential and reduces firing frequency. (Right) Representative time series adapted from Fig. 2 D–F in (19) illustrating pump-mediated adaptation in response to a sustained increase in input (top trace). Color coding corresponds to the components depicted in the schematic on the left. Input offset produces the mirror-image undershoot.

That the electrogenic pump shapes excitability is well established. Early work showed that pump activity can inhibit impulse firing in a sensory neuron (9), and a slow afterhyperpolarizing pump current follows periods of elevated spiking across many preparations (10–12), producing activity-dependent reductions in excitability consistent with slow SFA (13,14). More broadly, pump electrogenicity shapes bursting, network rhythms, high-frequency signaling, integration timescales, and excitability (15–25). That the pump can itself generate slow SFA has in fact been proposed before, in specific conductance-based models (22,26), but as a numerical observation in particular models rather than a general mechanism. And yet each ingredient of that mechanism — the per-spike sodium influx, the pump’s 3:2 stoichiometry and its sodium-sensitivity, the *f* –*I* curve, and potassium leak — has been measured for decades; what has been missing is the quantitative link that turns these separately known quantities into closed-form predictions of adaptation strength and timescale.

From a conductance-based model with dynamic ion concentrations we obtain closed-form expressions for both the strength of this adaptation and its timescale, tied to directly measurable quantities — and the two turn out to be linked rather than independent. Their behavior is captured by two interpretable numbers: how much of the additional sodium load that follows an input change enters through spikes rather than through synaptic input (the spike-to-input sodium ratio, *β*), and how fully the pump’s own current feeds back onto firing (the pump-impact coefficient, *η*). Crucially, the pump’s effect on firing is not its current alone but that current weighted by the cell’s input sensitivity — the slope of the *f* –*I* curve — so a pump current long dismissed as too small to matter can, where that slope is steep, produce substantial adaptation; pump-induced SFA should therefore be more widespread than its modest current suggests. The same framework ties adaptation to the energetics of spiking: the feedback is driven by exactly the sodium each spike admits and must restore, the dominant metabolic cost of the action potential, so a cell’s adaptation strength and its per-spike energy cost are set together — and, with the other adaptation currents silenced, the relation runs backwards to read a spike’s metabolic cost off the adaptation that remains.

These results place adaptation among the basic consequences of maintaining ionic gradients, alongside the cell’s energy budget and its firing dynamics. The framework is directly testable. Most decisively, because the adaptation is generated by the pump rather than by specialized channels, a slow component of the predicted magnitude and timescale should survive pharmacological block of the canonical adaptation currents, be abolished by pump inhibition (e.g. ouabain), and scale with per-spike sodium influx. Moreover, because potassium leak and other sodium- or concentration-sensitive currents enter only through the pump-impact coefficient *η*, manipulating them should shift the degree of adaptation in the predicted way.

## 4 Results

### 4.1 SFA conditions are met in any sodium-based electrically excitable cell

The minimal two-ingredient model proven in Appendix 7.1 (Fig. 4) is realized for free in any sodium-based spiking cell: sodium influx through voltage-gated channels makes intracellular sodium a slow spike-tracking variable, and the Na^+^/K^+^ pump that maintains the driving gradient (27) supplies the electrogenic negative feedback.

#### 4.1.1 Intracellular sodium concentration is a slow spike-tracking variable

Intracellular sodium concentration acts as a slow spike-tracking variable whose behavior can be described as a simple relaxation process with a steady state and characteristic time constant. To derive these dynamics, we consider the flux of sodium ions across the cell membrane.

Changes in intracellular sodium concentration are driven by the net flux of sodium ions across the cell membrane. Because extracellular sodium concentrations greatly exceed intracellular concentrations, sodium ions passively enter the cell when sodium channels open. To maintain ionic homeostasis, sodium ions are also actively transported against their gradient by the Na^+^/K^+^ pump. The resulting intracellular sodium dynamics can therefore be expressed as

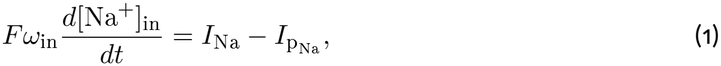

where 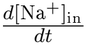 is the change in intracellular sodium concentration over time, *I*_Na_ is the sum of passive inward sodium currents, 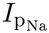 is the pumped outward sodium current, *F* is the Faraday constant, and *ω*_in_ is the intracellular volume.

Active sodium transport, and thus the outward current it generates, increases monotonically with intracellular sodium concentration (28), as a higher intracellular sodium concentration promotes sodium binding to the pump. Approximating this dependence as locally linear yields

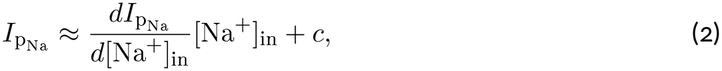

where 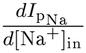 is the local slope of the active sodium current dependence on intracellular sodium, and *c* is an arbitrary offset. Plugging this in Eq. 1 and rearranging to get a relaxation function for [Na^+^]_in_ gives

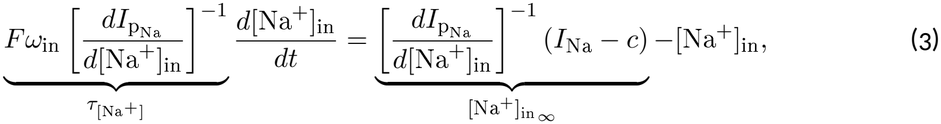

where the time constant of intracellular sodium concentration changes, 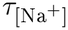, is proportional to intracellular volume, and inversely proportional to the local sodium sensitivity of the pump, 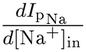. This expression highlights two factors that make intracellular sodium dynamics slow: it is a bulk concentration variable, and its restoration is mediated by active transport rather than a large passive membrane conductance.

Equation 3 furthermore shows that the steady-state intracellular sodium concentration, [Na^+^]_in*∞*_, depends on the influx of passive sodium currents, *I*_Na_. This influx increases with firing frequency, establishing [Na^+^]_in_ as a slow and spike-tracking variable.

#### 4.1.2 The electrogenic Na^+^/K^+^ pump provides negative feedback to the membrane equation

The Na^+^/K^+^ pump negatively couples intracellular sodium concentration to the membrane equation because it generates a net outward current. Let 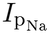 denote the current associated with active sodium transport. Because the pump exchanges three intracellular sodium ions for two extracellular potassium ions,

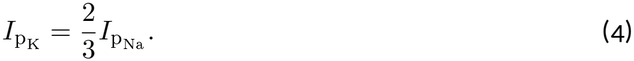

The total pump current is therefore

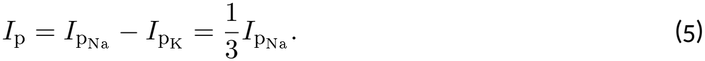

Because this net pump current is outward and therefore hyperpolarizing, it provides a negative feedback to the membrane equation.

### 4.2 Na^+^/K^+^-pump-based SFA strength is significant

Although the Na^+^/K^+^ pump necessarily generates SFA, this effect is often assumed to be negligible. Here, however, we show that it is likely substantial across many cell types and firing regimes. To quantify adaptation strength, we define the adaptation index as in (29):

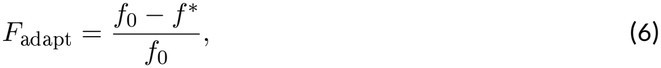

where *f*_0_ is the initial firing frequency and *f* ^*\**^ is the steady-state firing frequency.

To furthermore consider adaptation strength in a mean-driven regime where a cell is tuned to sustain firing at a non-zero firing rate, we here define a baseline-corrected adaptation index, 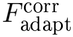 :

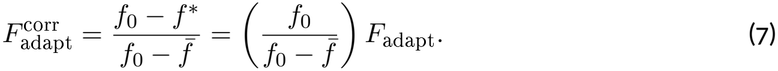

The baseline-corrected adaptation index is given in relation to a baseline firing rate, 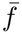. At this baseline firing rate, no adaptation occurs, as this is considered the operating point of the cell for which the pump is tuned to maintain ionic homeostasis and intracellular sodium concentrations (Eq. 3) are in steady state. Note that if the baseline firing rate is zero, the baseline-corrected adaptation index equals the canonical adaptation index.

#### 4.2.1 SFA strength depends on sensitivity and per-spike metabolic cost

The negative feedback of the Na^+^/K^+^ pump on firing frequencies can be quantified through its effect on the cell’s input–output relationship, the *f* –*I* curve, and in particular on the rate at which firing changes with input — the slope of that curve, which we refer to as the cell’s *sensitivity*. Because the Na^+^/K^+^ pump evolves slowly relative to the interspike interval, its current can be treated as approximately constant on the timescale of spiking, and therefore effectively shifts the input current, *I*_in_, so that

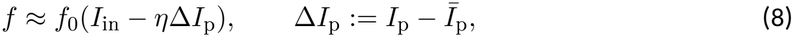

where *I*_in_ is the synaptic input current (specified further in Eq. 10), Δ*I*_p_ is a shift in pump current with respect to a baseline pump current, *Ī*_p_, and *η* is the **pump-impact coefficient**: the pump’s effective impact on firing per unit change in its own current, equal to one when the pump current is the only current that shifts the firing rate as concentrations change. It departs from one because the slow concentration changes that follow spiking also act on other membrane currents. Shifts in their reversal potentials reduce currents in their respective directions and can lower *η* below one — dominated by the reduction in hyperpolarizing potassium leak, whose reversal is especially sensitive to the small extracellular potassium pool (23), with a magnitude set by the leak conductance and the concentration-sensitivity of its reversal together, not by the conductance alone (Appendix 7.2). Conductances gated by the same signal, such as sodium-activated potassium channels, would by the same token reinforce the pump and raise *η* above one.

The derivations that follow carry *η* explicitly; we set the idealized value *η* = 1 only where noted, as in the L5 estimates and the model validation below. It is furthermore assumed that the system is tuned so that for a given baseline input, *Ī*_in_, the hyperpolarizing effect of the pump current is accounted for by an inward current of equal magnitude as previously hypothesized in (19).

According to Eq. 8, the steady-state firing frequency, *f* ^*\**^, depends on the steady-state pump current. Because the pump current depends on intracellular sodium concentration (Eq. 2), its steady state is determined by the balance between sodium influx and pump-mediated removal. Setting the sodium concentration dynamics (Eq. 1) to zero and substituting the definition of the net pump current (Eq. 5) gives

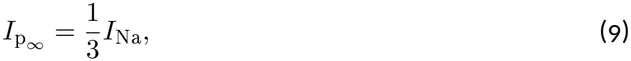

which shows that the magnitude of the steady-state pump current is scaled by the sum of the inward sodium currents. As the time constant of sodium concentration dynamics (Eq. 3), and thus the pump current (Eqs. 2 , 5), far exceeds that of sodium currents associated with action-potential firing, the pump dependence on inward sodium can be approximated by its time-average,

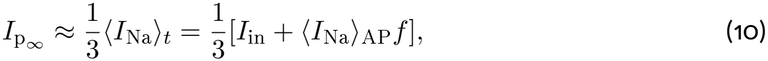

where the inward sodium currents are decomposed into a relatively constant sodium-based synaptic input current, *I*_in_, and a frequency-dependent component, *⟨I*_Na_*⟩*_AP_*f*. Here, *⟨I*_Na_*⟩*_AP_ denotes the average sodium influx per action potential. (We treat synaptic drive as an effective sodium-carrying current, *I*_in_; in reality it is a conductance whose sodium load depends on driving force.) In this point-neuron treatment, synaptic sodium joins the same pool as spike sodium.

Inserting Eq. 10 into Eq. 8 gives an implicit equation for the steady-state firing frequency. Defining deviations from a baseline input and baseline firing frequency,

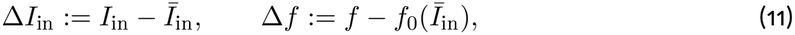

we obtain

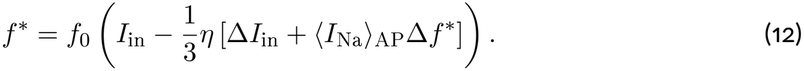

Because *f* ^*\**^ appears on both sides of Eq. 12, the steady-state firing frequency must be obtained numerically. In practice, Eq. 12 can be solved via root finding using the neuron’s initial *f* –*I* curve *f*_0_(*I*_in_), the average sodium influx per action potential, *⟨I*_Na_*⟩*_AP_, the baseline input *Ī*_in_, and an estimate for the pump-impact coefficient, *η*. The adaptation index then follows from Eq. 6. Note however, that if we treat the adaptation that arises from pumping excess synaptic sodium ions as a lower bound, the input change will effectively be attenuated by at least 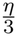(33% for a pump-impact coefficient of one). Depending on the slope of the *f* –*I* curve, this could already lead to substantial SFA.

#### 4.2.2 General relations between sensitivity and per-spike metabolic cost predict significant SFA in many cell types

Having established that intracellular sodium and the electrogenic pump supply the two ingredients for SFA, we now ask how strong and how fast the resulting adaptation is in a general sodium-based cell. We derive closed-form approximations for the adaptation index *F*_adapt_ and its time constant by linearizing the initial *f* –*I* curve; the cortical neurons of the next section then serve to test this linearization against their full, measured *f* –*I* curves.

First, we assume that the initial *f* –*I* curve is locally linear around a given input *I*_in_, so that

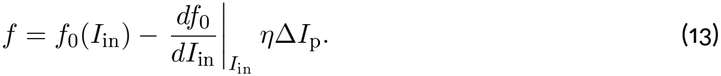

Second, because the *f* –*I* curve is assumed to be locally linear, we can define a constant ratio, *β*, between the total spike-averaged transmembrane sodium influx at the site of action potential generation, *⟨I*_Na_*⟩*_AP_, and the spike-averaged synaptic input current, *⟨I*_in_*⟩*_AP_ (from here on referred to as the spike-to-input sodium ratio):

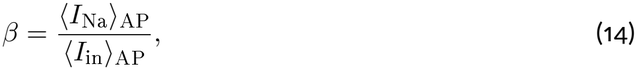

where

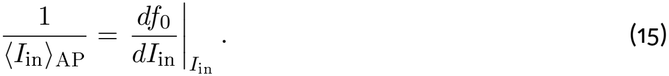

We call *β* the **spike-to-input sodium ratio**, defined in words as the sodium entering with one *additional* action potential relative to the additional synaptic input needed to evoke it. The word “additional” is load-bearing: the denominator is the input required per *extra* spike — the slope of the *f* –*I* curve — not an average over all spikes. Equivalently, *β* is the per-spike sodium cost multiplied by the cell’s input sensitivity; we use the ratio here as the definition and return to the product as an interpretation in the Discussion.

Substituting Eqs. 14 and 15 into the steady-state condition for intracellular sodium concentration, Eq. 10, and solving Eq. 13 for the steady-state firing frequency yields

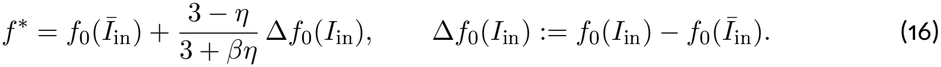

From this expression we obtain adaptation index

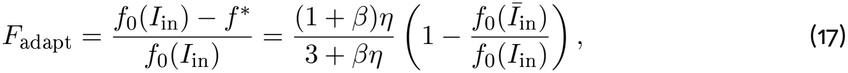

and, by substituting Eq 17 in definition 7, we obtain the baseline-corrected adaptation index,

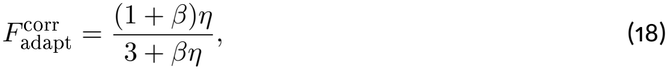

which entirely depends on the spike-to-input sodium ratio, *β*, and the pump-impact coefficient, *η*. It exceeds 50% whenever *η*(2 + *β*) *>* 3 — at *η* ≈ 1 this is simply *β >* 1 — and at the opposite extreme, *β* = 0, where no transmembrane current amplifies the synaptic drive, it is still *η/*3 (33% at *η* ≈ 1). Pump-induced SFA is therefore expected to be substantial wherever *η* ≈ 1 and *β ≳* 1, and attenuated only where the pump-impact coefficient is small, as when a concentration-dependent reversal shift opposes the pump — most readily through a strong potassium leak (*η ≪* 1; see Appendix 7.2).

Interestingly, linearizing the *f* –*I* curve also allows us to approximate the SFA time constant, *τ*_*f*_ (see Appendix 7.3 for derivations):

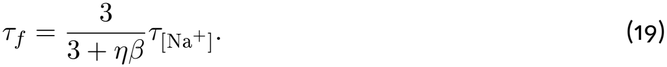

This relation shows that a high spike-to-input sodium ratio (*β >* 1) not only leads to a high SFA index, but also increases the speed with which full adaptation strength is reached. In other words, a single cellular property — the spike-to-input sodium ratio — governs both how strongly and how quickly a cell adapts. It furthermore shows that, as also shown for calcium-dependent adaptation mechanisms (5), slow sodium concentration dynamics (with time constant 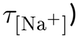 could drive relatively faster SFA 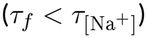.

Collecting these results, the dimensionless character of pump-induced SFA is governed entirely by *η* and *β*: the baseline-corrected strength 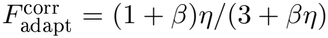 (Eq. 18); the timescale ratio 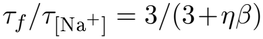 (Eq. 19); and the factor *η* by which an unmodeled current with a concentration-dependent reversal potential, such as a potassium leak, biases the per-spike energetics inferred below (Appendix 7.2). Two dimensional quantities set the scales on which these numbers act: the sodium-relaxation time 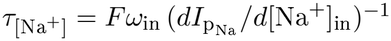 (Eq. 3) fixes the absolute timescale, and the initial *f* –*I* curve *f*_0_ converts the baseline-corrected strength into the index realized at a given operating point (Eq. 17). Pump-induced SFA is thus set by two dimensionless control parameters and two cellular scales.

#### 4.2.3 Experimentally recorded sensitivities and per-spike metabolic cost predict significant SFA in three L5 neurons

Here we use Eqs. 6, 7, and 12 (approximating a pump-impact coefficient of one, *η* ≈ 1) to infer Na^+^/K^+^-pump-induced SFA from experimental data of layer 5 mouse somatosensory (L5) neurons (see Methods 6.1). For the analysis presented in this article, we focused on this specific cell type, as reliable estimates are available both for the sodium influx per spike and for the initial *f* –*I* curve. In principle, however, the same analysis could be applied to any excitable cell type for which these quantities can be measured. Furthermore, because these estimates use the full measured *f*_0_ (Eq. 12) rather than the linear approximation of the closed form derived above (Eq. 17), they also test that linearization where it is least safe: near rheobase, where the *f* –*I* curve is most nonlinear.

Fig. 2 illustrates the predicted steady-state firing behavior obtained from Eq. 12. The steady-state *f* –*I* curve differs substantially from the initial *f* –*I* curve across a broad range of baseline inputs (Fig. 2 A). This difference is observed both in the fluctuation-driven regime, where the baseline input lies below the current rheobase (dark blue curves), and in the mean-driven regime, where the baseline input elicits tonic firing (lighter curves). The resulting adaptation index (Fig. 2 B) depends on the baseline operating point of the neuron. In the fluctuation-driven regime, the predicted adaptation index exceeds 50% for all three cells. The spike-to-input sodium ratio inferred for these cells (Eq. 14) ranges from 2–4 near rheobase to slightly above 1 at higher input — so *β >* 1 throughout — placing them in the regime where the closed form predicts a baseline-corrected index above 50% (at *η* ≈ 1); the estimates from the full *f* –*I* curves agree, so the linearization holds even near rheobase.

**Figure 2:**
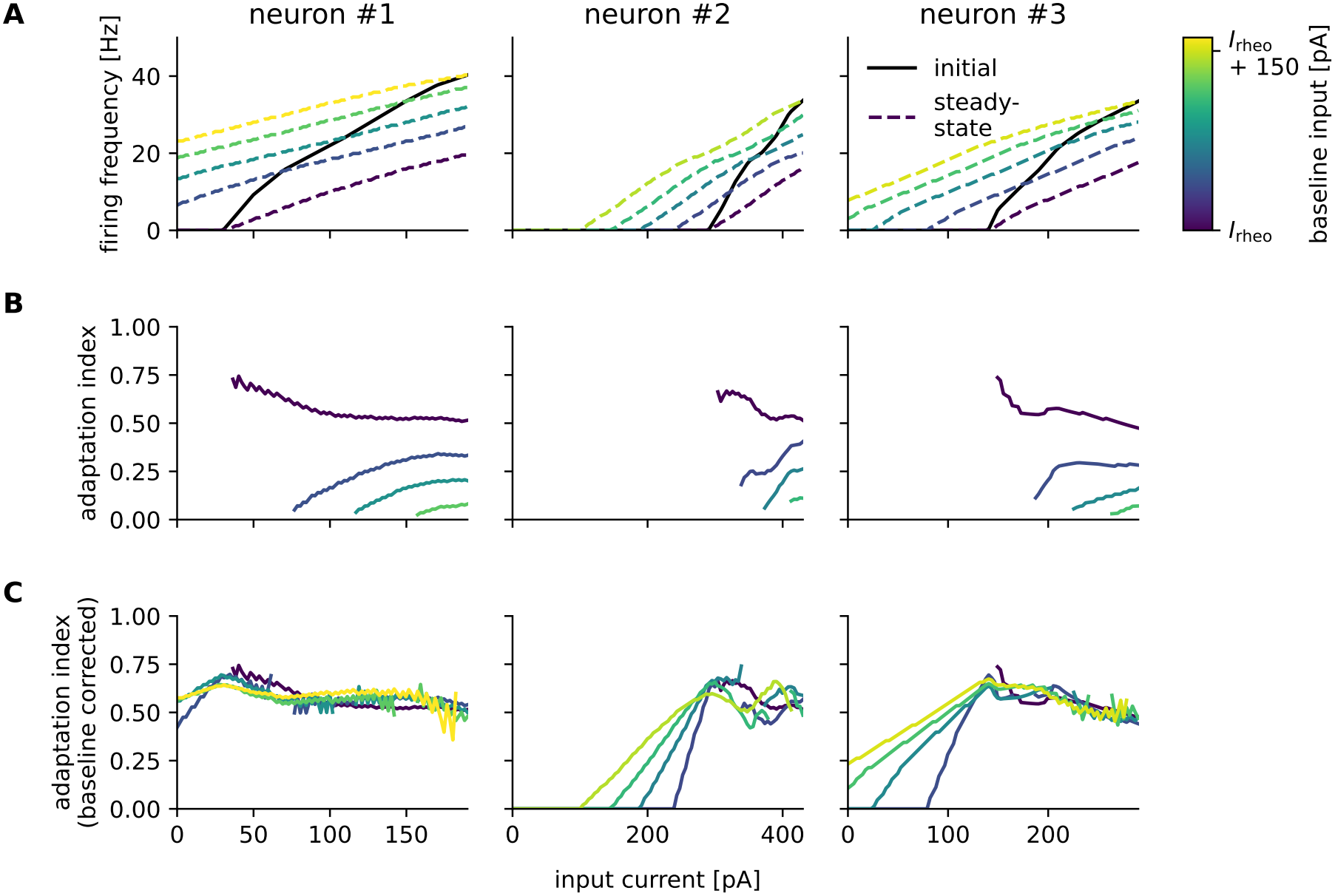
Assimilated data from three layer 5 somatosensory cortex mouse neurons predict pump-induced adaptation indices of up to 70%. (A) Initial (solid line), and steady-state (dashed line) firing frequency predictions for various baseline inputs, color coded by their distance to the current rheobase, assuming *η* ≈ 1. For inputs below a given baseline, the steady state lies above the initial response. All steady-state firing-rate curves differ substantially from their initial counterpart. (B) For input deviations larger than 10 pA from the baseline input, the adaptation index *F*_adapt_, *i*.*e*. the relative rate reduction between initial and steady-state firing (Eq. 6), for various input currents and baseline inputs ranges from 10–40% in the mean-driven regime (lighter lines) to about 70% in the fluctuation-driven regime (darkest line). (C) Baseline-corrected adaptation indices, 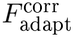 , *i*.*e*. the adaptation index normalized to the baseline firing rate (Eq. 7), show similarly high magnitudes in the fluctuation-driven (darkest line) and the mean-driven (lighter lines) regime. In mean-driven regimes (lighter lines), rebound spikes occur for sub-current rheobase inputs at increasingly lower rates (closer to the initial firing rate of zero) when inputs are reduced, leading to positive baseline-corrected adaptation indices below current rheobase.

In the mean-driven regime, adaptation indices remain substantial, typically ranging between 10–40% for input deviations larger than approximately 10–20 pA from the baseline input. If adaptation index is treated as a relative reduction with respect to the baseline frequency (Eq. 7), however, firing rate reductions are in the 40–70% range (Fig. 2 C), highest just above rheobase, where *β* is largest, and declining toward 50% or below as the *f* –*I* slope flattens at high input.

Note that the adaptation index, *F*_adapt_, is only defined when the steady-state firing frequency is lower than the initial firing frequency (*f* ^*\**^ *< f*_0_), and is therefore only plotted in this regime (Fig. 2 B). Nevertheless, the baseline-corrected adaptation indices, 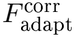 , in Fig. 2 C show that strong pump-mediated effects also occur outside this regime. In particular, when the neuron operates in a mean-driven regime, sufficiently negative input perturbations can initially silence the cell but subsequently lead to renewed spiking once sodium concentration relaxes and the pump current decreases. This mechanism predicts a form of pump-mediated spontaneous firing following transient silencing.

### 4.3 Na^+^/K^+^-pump-based SFA can be used as a proxy for ion-homeostatic mechanisms and metabolic demand

The same relations that describe pump-induced SFA (Eqs. 3, 5, 8) can be inverted to recover cellular properties that are difficult to measure directly (see Appendix 7.4 for derivations). In an idealized current-clamp experiment in which all other adaptation mechanisms are pharmacologically blocked, and in which the injected current, unlike synaptic input, carries no sodium (Appendix 7.4), the observed decay from *f*_0_ to *f* ^*\**^ (Fig. 3 A–B) can be used to infer the spike-averaged pump current — and hence the sodium influx, i.e. the AP-based metabolic cost (Eq. 56), and the sodium-relaxation time constant (Eqs. 3, 49). We validate this in a biophysically realistic model: an extended Traub–Miles neuron with concentration dynamics and an electrogenic pump (see Methods 6.2), where SFA-based inference recovers the model’s ground-truth per-spike energetics at low to moderate rates, underestimating them at high rates (Fig. 3 C) and pump time constant (Fig. 3 D–E). As the time constant is known to be proportional to the ion-sensitivity of the Na^+^/K^+^ pump (Eq. 3), this inferred time-constant can subsequently be used to estimate Na^+^/K^+^ pump properties. Due to the lack of potassium-specific leak in the Traub-Miles model, spike energetics inferred by Eq. 56 close to the baseline firing rate are very close to ground truth. When adding an explicit concentration-dependent potassium leak however, AP-cost estimates underrepresent the underlying energetics by a factor of *η* (see Appendix 7.4).

**Figure 3:**
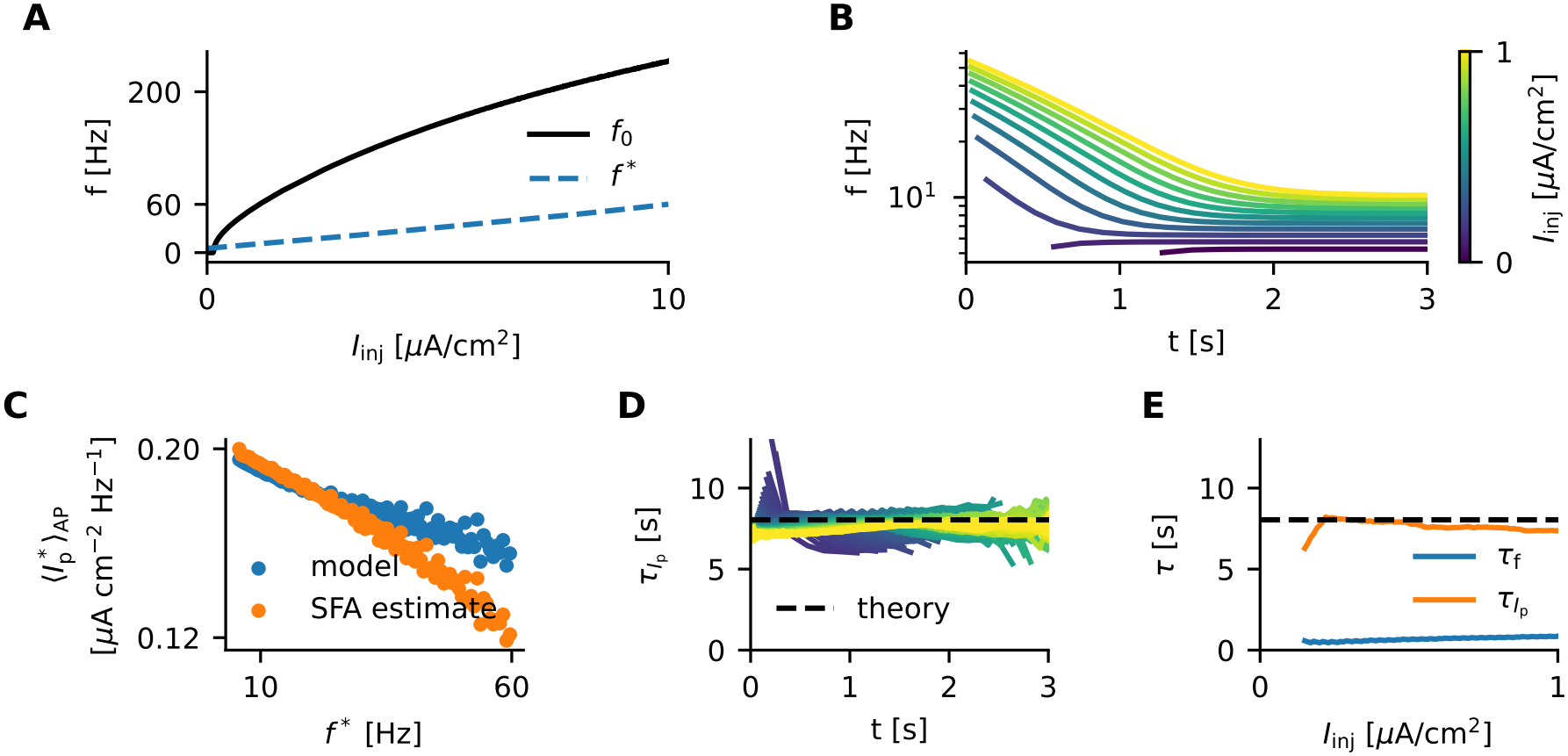
Neuron energetics and pump dynamics inferred from a simulated current-clamp protocol in a biophysical neuron model. (A) Simulated initial, *f*_0_, and steady-state, *f* ^*\**^, *f* –*I* curves. (B) Transient firing frequencies for various low constant current injections, *I*_inj_ (here sodium-free injected current; Appendix 7.4). For this range of current injections, all firing rates can be mapped to an equivalent steady-state firing-rate in panel A. (C) SFA-based inference (orange) and model ground truth (blue) of spike-averaged energetic requirements, 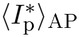. (D) SFA-based inference for various current injections (colors as in B) and theoretical (dashed line) pump-current time constant, 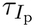 , which equals 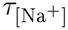 for the linear pump of Eq. 20. (E) SFA time constant, *τ*_f_, is an order of magnitude shorter than the intrinsic (open-loop) time constant of its driver, 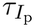 .

**Figure 4:**
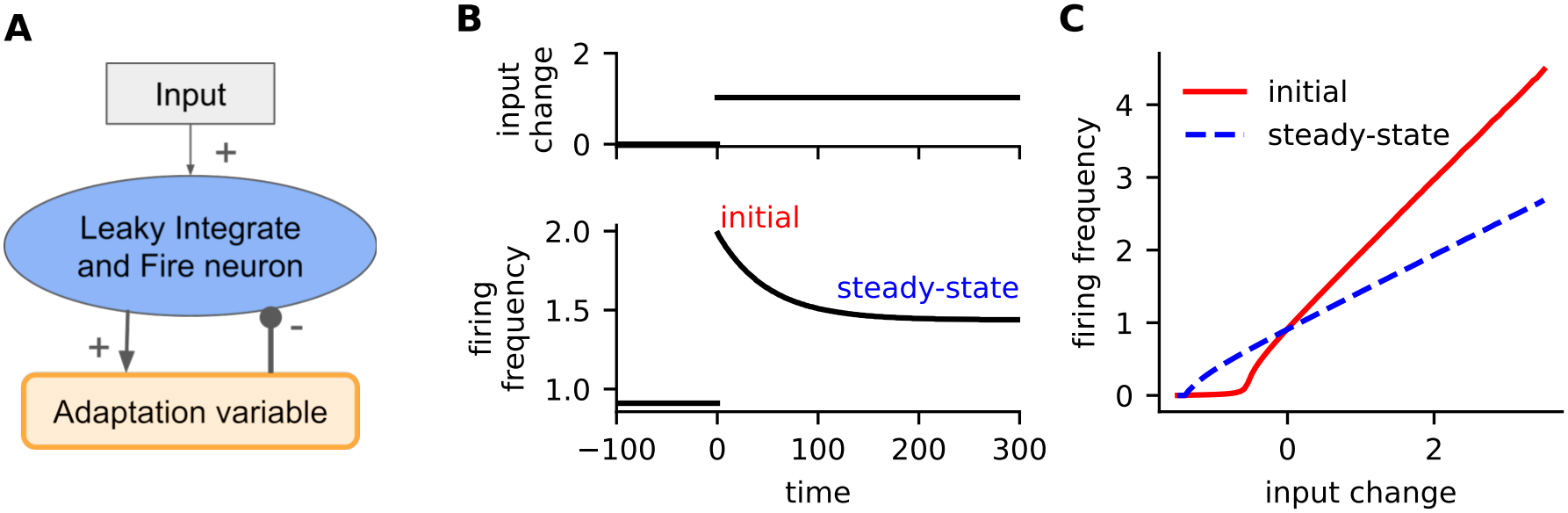
A minimal version of the dimensionless Leaky-Integrate-and-Fire (LIF) neuron with a simple, slow spike-tracking variable that couples negatively to the membrane equation (see Eqs. 21, 22, 23) suffices to induce spike-frequency adaptation (SFA). (A) Model diagram. (B) A positive input change (top) results in an initial frequency increase, followed by a relative frequency decrease that settles at a steady state (bottom). (C) Generally, the steady-state frequency (blue, dashed) differs from the initial firing frequency (red), where a positive input change leads to a lower steady-state firing frequency, and a negative input change results in a higher steady-state firing frequency.

Taken together, the presented framework not only links metabolic spike-cost estimates to effective and significant SFA, but also provides a route to approximate metabolic properties from experimentally observed SFA.

## 5 Discussion

Our results suggest a reinterpretation of spike-frequency adaptation (SFA); rather than arising solely from specialized adaptation currents, a substantial component of adaptation can emerge as a direct consequence of the electrogenic homeostatic mechanism that energetically supports sodium-based signaling.

### 5.1 Adaptation and the metabolic cost of spiking

#### Adaptation is tied to the cost of a spike

The gain of the pump’s adaptive feedback is fixed by biophysics: it equals one-third of the sodium a spike admits (Eq. 10), the dominant metabolic cost of the action potential. The adaptation a cell expresses rises with this cost but is further shaped by its input sensitivity (through *β*) and by how much of the pump current reaches firing (*η*) — so adaptation scales with the spike cost rather than reporting it alone. Because one quantity, the per-spike cost, sets both the energy budget and this intrinsic adaptation gain, the two cannot be tuned independently through the spike. Evolutionary pressure for energy-efficient spikes therefore tends to lower a cell’s intrinsic adaptation as a byproduct, so a cell that needs strong adaptation yet spikes efficiently must obtain it elsewhere; expensive spikes, conversely, impose substantial adaptation that must be either tolerated or suppressed at a cost — the trade-off we turn to next.

#### What sets the adaptation index

The baseline-corrected index depends on just two dimensionless quantities, the spike-to-input sodium ratio *β* and the pump-impact coefficient *η* (Eq. 18). Read as a product, *β* = per-spike sodium cost × sensitivity, where sensitivity is the slope of the *f* –*I* curve — equivalently, the inverse of the *marginal input cost*, the extra synaptic input a cell needs to fire one more spike. For *η* ≈ 1, adaptation exceeds 50% when *β >* 1, that is, when spikes rather than synaptic input supply most of the *additional* sodium load that follows an input change. Weakening adaptation therefore means lowering *β* or *η*, and whether that is cheap or costly depends on which knob the cell turns. (Whether weaker adaptation is itself desirable is function-dependent — adaptation is frequently useful in its own right; here we simply ask what weakening it would cost.)

#### Lowering *β*: one energetically-costly route, one not

*β* falls either when sensitivity drops — raising the marginal input cost, so that more of the drive per spike must arrive as synaptic current — or when the per-spike sodium cost itself drops. The first is metabolically expensive, because synaptic transmission carries costs beyond postsynaptic ion restoration (30,31). The second is not: reducing the overlap between the sodium and potassium currents during the spike lowers the per-spike sodium cost and *raises* action-potential efficiency (32,33), with the *f* –*I* curve held fixed. In any cell whose spikes are not already maximally efficient, this route dampens SFA while *saving* energy rather than spending it; only once spike generation reaches its efficiency ceiling is the cell forced back onto the costly synaptic route. (*β* is a marginal ratio of sodium fluxes per additional spike, not a tissue-level budget, so cell-wide allocations dominated by postsynaptic currents do not bear on it directly.)

#### Lowering *η* also costs energy

The second knob reduces how much of the pump current becomes hyperpolarizing feedback. In a point neuron, a concentration-dependent reversal shift — for instance from a potassium leak at the site of action potential generation — can lower *η* (Appendix 7.2); but holding the operating point fixed requires an equal, opposing sodium leak, which raises pump load and hence the cost of maintaining the gradients.

#### Another evolutionary advantage of efficient spikes

Two of the three routes thus trade weaker adaptation for higher metabolic expenditure, and only the efficiency route is free. Because energetic efficiency is under strong selection (34), this gives a further reason to expect efficient spikes wherever adaptation is to be avoided — and, conversely, substantial pump-induced SFA wherever adaptation does not compromise function. A cell that must sustain non-adapting firing *and* already spikes efficiently has no free route left: it can suppress SFA only by paying, through a higher marginal input cost or the compensatory leak a lower *η* demands.

#### Fast-spiking interneurons

These cells adapt only weakly (35), yet carry both ingredients of a high *β*. Their steep *f* –*I* curves give high sensitivity, and their spikes are genuinely costly: Carter & Bean (36) found that fast-spiking neurons admit roughly twice the minimal sodium per spike, precisely because the brief spike leaves sodium channels incompletely inactivated so that sodium influx overlaps potassium efflux. A high *β* on its own would predict strong adaptation, so their classically weak SFA requires a correspondingly low *η* — consistent with their low input resistance (37), though that alone does not prove the leak is carried by potassium. Critically, the free efficiency route is closed to them: the current overlap that makes their spikes costly is inseparable from the brief spike that makes them fast, so they cannot cheapen the spike without ceasing to be fast-spiking. Suppressing SFA therefore costs them. Because the required reduction in *η* scales with *β*, which is not precisely known here, we frame this as a falsifiable prediction rather than a fit: selectively reducing the native potassium leak of fast-spiking interneurons should unmask a slow pump-induced adaptation component. A clamp-added leak would not test it, since its fixed potassium reversal changes sensitivity without changing *η*.

#### Testable predictions

The explicit link between SFA, *β*, and *η* yields three experimental tests: cells with larger *β* should adapt more strongly; cells matched on their *f* –*I* curve but with larger per-spike sodium influx should adapt more; and cells with a larger native, concentration-sensitive potassium leak should adapt less.

### 5.2 Pump-induced SFA timescale estimates and function

A central consequence of our framework is that the SFA time constant is not a single number but decomposes into separable cellular properties: the intrinsic sodium-relaxation time is set by cell volume and the local slope of the pump current–sodium relation (Eq. 3), while the expressed SFA time constant *τ*_*f*_ rescales it by the loop gain — the spike-to-input sodium ratio *β* and the pump-impact coefficient *η* (Eq. 19).

Measured sodium-relaxation and pump-associated afterhyperpolarization time constants span the second-to-minute range (21,38–40), and this heterogeneity follows directly from the biophysics that sets the pump–sodium slope: pump density, extracellular potassium (41), and the Na^+^/K^+^-pump *α*-isoform, whose variants differ in ion affinity and transport efficacy (42). Regulating pump expression or subunit composition could therefore give different cell types a biologically accessible handle for tuning their adaptation timescale to their computational role (42,43).

Because the expressed SFA time constant *τ*_*f*_ is always shorter than this sodium-relaxation time, and shrinks as the spike-to-input sodium ratio grows (Eq. 19), pump-induced SFA spans a range of timescales rather than being uniformly slow. In low-*β* cells *τ*_*f*_ is expected to stay in the seconds range: the full adaptation index of Fig. 2 is then approached only for stimuli long relative to *τ*_*f*_ , and the expressed fraction scales with stimulus duration, so pump-induced SFA acts as a slow, late-phase component that keeps adapting after faster channel-based mechanisms have saturated. Higher *β* shortens *τ*_*f*_ by the factor (3 + *ηβ*)*/*3, about two- to threefold for the *β* ≈ 2–4 inferred for L5 neurons. Pump-induced SFA therefore reaches the sub-second range only where the sodium-relaxation time is itself short, as in compartments with a small volume-to-pump ratio (Eq. 3). Shaping the first hundreds of milliseconds from a seconds-scale relaxation would require *ηβ* of order ten or more, as in the model of Fig. 3, whose spikes are several times costlier than the minimum. Cells that hold their pump-impact coefficient low, such as the fast-spiking interneurons discussed above, forgo even this speed-up: their loop gain *ηβ* stays modest, so *τ*_*f*_ remains in the slow range and their already-weak adaptation is easily missed on short protocols.

### 5.3 Spontaneous firing might be inevitable

The same analysis suggests a second, more contingent possibility. Under the additional assumption that the pump and sodium leak are balanced to hold a non-zero firing set point (with the baseline compensation of Eq. 8), spontaneous firing becomes as intrinsic as adaptation — two faces of one mechanism, since the tuning that yields clean adaptation also yields rebound firing when input is removed.

Many intrinsic and extrinsic mechanisms have been proposed to initiate spontaneous activity, and its functional significance remains debated, with recent proposals casting it as metabolically protective (44). Our results point to an additional structural contribution: when pump electrogenicity is balanced against sodium leak to hold a non-zero firing set point — a maintained steady state, not a transient — removing input is itself sufficient to sustain firing: cessation of spiking lowers intracellular sodium, weakens the hyperpolarizing pump current, and releases the brake on excitability until spikes recur (Fig. 2). Part of spontaneous activity may then require no dedicated adaptive explanation, emerging from the same biophysical constraints that make SFA unavoidable; related pump-driven transitions between quiescent and active states have been described before (25,45).

### 5.4 Combination of the pump with other adaptation mechanisms

In physiological settings the Na^+^/K^+^ pump is not the only driver of SFA: adaptation is typically shaped by several coexisting processes with distinct gains and timescales, producing multiexponential or power-law dynamics linked to efficient coding, temporal whitening, and broad-timescale history dependence (46–48). Phenomenological models capture their sum as a generalized adaptation current or kernel (49). How much the pump contributes therefore depends on the other processes present — but it is expected to remain substantial, through its large gain (a third of the spike-associated sodium influx, Eq. 10) and an expressed timescale that is slow in most cells, though it shortens as *β* grows (Eq. 19), making the pump the dominant late-phase contributor even when faster channel-based mechanisms set the initial response.

Crucially, these additional mechanisms do not alter our central conclusion. Unlike channel-based adaptation, which depends on specialized molecular machinery, pump-mediated adaptation follows from the energetic requirements of maintaining ionic gradients and is therefore expected in any sodium-based excitable cell, unless other adaptation mechanisms mask it. Our treatment isolates the sodium arm of this feedback, taking extracellular potassium as enslaved to sodium (19,50), so that its reversal-potential effect enters through *η* (Appendix 7.2); potassium dynamics beyond this approximation add a parallel slow process with two distinct effects: a further shift in the potassium reversal potential weakens adaptation, while stimulation of pump turnover strengthens it. We also consider only the pump’s feedback at the site of action potential generation, where spike sodium enters; pumps in other compartments clear sodium from back-propagating spikes and from remote synaptic input, which lies outside this point-neuron treatment.

More broadly, the present work suggests that SFA is not merely a specialized computational feature implemented by particular ion channels, but an emergent consequence of the physical and energetic requirements of electrical signaling. In this view, adaptation is not simply added to neural dynamics by evolution; rather, it arises naturally from the need to maintain the ionic gradients that make signaling possible in the first place. This perspective unifies adaptation, ionic homeostasis, and cellular energetics within a common framework and predicts a direct relationship between the metabolic cost of spiking and the strength of adaptive feedback.

## 6 Methods

### 6.1 SFA estimates from experimental data

To infer Na^+^/K^+^-pump-induced SFA from real cells, Eqs. 6, 7, and 12 were solved using experimental data. The average sodium influx per action potential, *⟨I*_Na_*⟩*_AP_, was obtained from estimates of ATP consumption per spike in the axon initial segment (AIS) of mouse somatosensory layer 5 pyramidal cells reported by (51). This estimate relies on the assumption that the distribution of Na^+^/K^+^ pumps across the membrane correlates with sodium influx, implying a high pump density in the AIS where sodium entry during spikes is largest. The initial *f* –*I* curve, *f*_0_, was obtained from three tonically spiking neurons out of four electrophysiology recordings of mouse somatosensory layer 5 pyramidal cells in the Allen Cell Types Database. The initial *f* –*I* curve was estimated from the current-clamp protocol, where the first inter-spike interval (ISI) for a current injection was used to estimate *f*_0_. Because the baseline input current, *Ī*_in_, in a physiological setting is not known, we evaluated Eq. 12 across a range of baseline inputs. Lastly, *β* was inferred from the *f* –*I* curves and AP sodium influx as defined in Eq. 14. This inference involves two approximations of opposite sign that partially offset: the numerator uses AIS sodium influx alone and omits somatic and back-propagating spike sodium, which underestimates *β*, whereas the denominator is taken from somatic current injection, while real synaptic input is mixed-cation and carries a different per-spike sodium load, biasing *β* in the opposite direction.

### 6.2 Biophysical model simulation

To verify that the derived formulas indeed suffice to infer intrinsic neuronal parameters in an idealized experiment, we simulated current-clamp experiments in a simple but biophysically realistic neuronal model. For this, we extended the non-adapting single-compartment Traub-Miles model (52) as altered in (53) with ionic concentration dynamics and a Na^+^/K^+^ pump similarly to (19).

For simplicity, the pump was implemented to have a linear dependence on intracellular sodium concentrations,

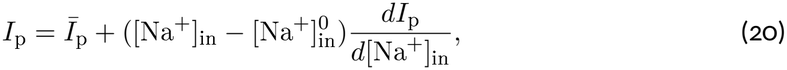

where the pump’s sensitivity to sodium concentration changes, 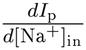 , was set to 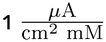. The baseline pump current, *Ī*_p_ was tuned to sustain the original model’s firing frequency at baseline current injections of 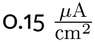. The injected current was furthermore not associated with sodium influx in the model, and the leak current present in the model was assumed to result from ion species that differ from sodium and potassium ions and did not influence pump dynamics (*i*.*e. η* = 1).

## 7 Appendix

### 7.1 Sufficient conditions for SFA: a minimal spiking model

To exemplify a minimal model that shows SFA, similarly to (54), we couple an adaptation variable, *a*, to the minimal version of the Leaky-Integrate-and-Fire (LIF) neuron (Fig. 4 A). As shown in the derivations below, the negative coupling of this slow spike-tracking variable to the membrane equation (Eq. 21) proves to be a sufficient condition to generate SFA, where a positive input change leads to an increased initial frequency and then gradually decays to a lower steady-state firing frequency (Fig. 4 B). Alternatively, when a neuron is originally in a tonically spiking regime, a negative input change leads to a reduction in firing frequency followed by an increase to a higher steady-state firing frequency (Fig. 4 C).

Let’s assume we have a LIF model extended with an adaptation current *a* that obeys the following dynamics:

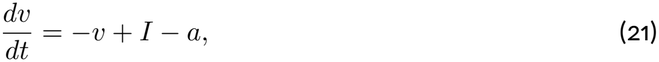

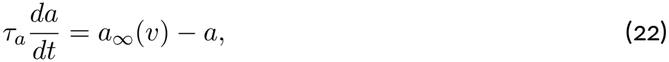

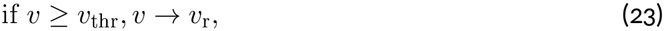

where *v*_r_ *< v*_thr_, and *τ*_*a*_ *>* 0.

#### Assumption 1.

Adaptation variable only increases by a fixed amount, *b*, during suprathreshold dynamics, *i*.*e*., when a spike is fired at *v* ≥ *v*_thr_.

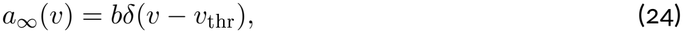

where *b >* 0.

The time evolution of *a* and *v* starting at initial state (*v*_r_, *a*_0_) for *v < v*_thr_ then reads

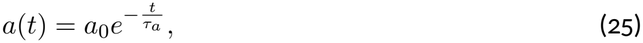

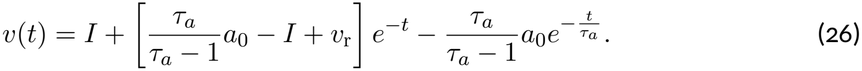

#### Assumption 2

Adaptation is significantly slower than spike dynamics, so that *τ*_*a*_ *>>* 1. In this case, 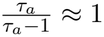, and we can simplify Eq. 26 to:

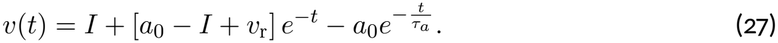

Furthermore, according to **assumption 2**, *a* is approximately constant on the time-scale of firing so that 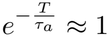. Plugging this in Eq. 27 and equating this to the threshold voltage gives

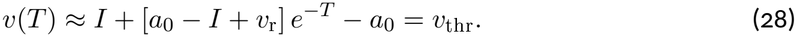

Solving for *T* gives

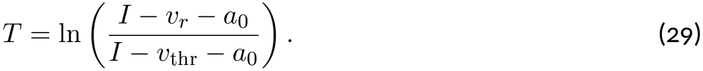

Now, we can find the steady-state period *T* ^*\**^ by identifying the steady-state for *a*, which settles at *a* = *a*_*∞*_(*v*). As this is defined by a delta function however (Eq. 24), we can simplify the expression by averaging *a*_*∞*_(*v*) over one period, *T* :

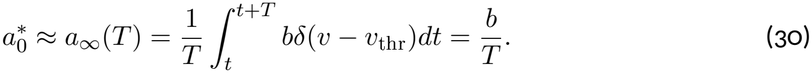

Plugging this in Eq 29 gives

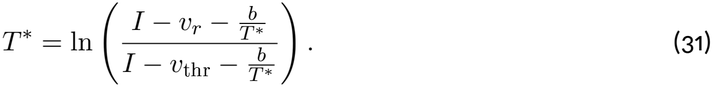

Assuming the adaptation variable is initially at zero, the initial frequency before adaptation kicks in is defined by setting *a*_0_ = 0 in Eq. 29:

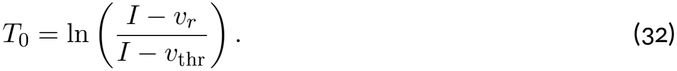

Although Eq. 31 is not analytically solvable for *T* ^*\**^, we can see that if an input, *I*, initially evokes tonic spiking so that *T*_0_ *>* 0, *T* ^*\**^ *> T*_0_, as *b >* 0, and *T* ^*\**^ *>* 0 has to hold to satisfy Eq. 31 under these conditions. This minimal model with a slow spike-tracking adaptation variable *a*, and a negative coupling of this variable to the membrane voltage exemplifies that these are sufficient conditions to obtain SFA.

#### 7.1.1 SFA in the mean-driven regime

##### Assumption 3

a neuron is in a tonically spiking regime driven by *Ī*, where the adaptation current is canceled out by an equal inward current 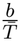 so that

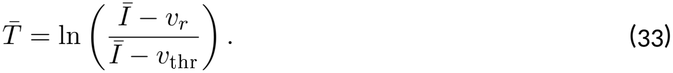

Then, a changed input, *I*, will lead to the following steady-state spike period:

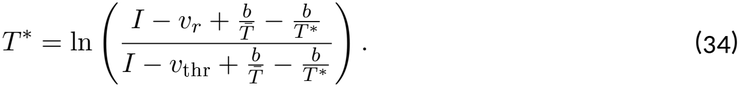

We now assume the input change is positive so that *I > Ī* and thus 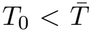 (see Eqs. 32 and 34). Now suppose 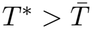. Then, a comparison between Eqs. 32 and 34 implies *T* ^*\**^ *< T*_0_, a contradiction. Hence, 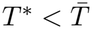, and therefore

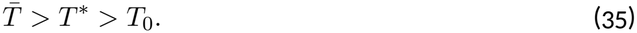

The argument for *I < Ī* is symmetric, where

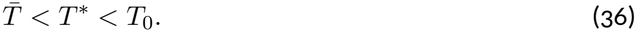

This derivation shows that an adaptation current in combination with a neuron in a mean-driven regime facilitates SFA for increases in activity, where activity gradually slows down, but also facilitates SFA for negative changes in inputs, where a decrease in activity (or even a full firing arrest) is followed by a relative increase in spike activity.

### 7.2 Reversal potential effects

The pump-impact coefficient *η* (Eq. 8) collects the effect of all currents besides the pump current that change as spikes alter ionic concentrations. Here we derive it for the leak currents, the case emphasized in the main text: ionic concentration changes affect reversal potentials, and thereby the driving force behind the quasi-constant sodium- and potassium leak currents (23). If leakage is low, its impact on *η* is also low; when leakage is significant, *η* can be substantially reduced (*η <* 1).

Generally, we can define the superposition of all concentration-dependent currents as an effective adaptation variable, *A*:

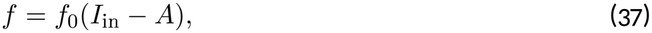

where

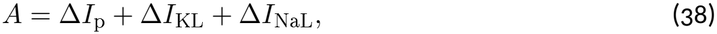

*I*_KL_ denotes potassium leak, and *I*_NaL_ denotes sodium leak.

Assuming potassium concentrations are enslaved to sodium concentrations, as in (50);

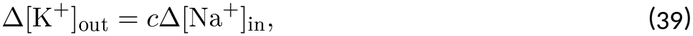

where *c* is a constant, all currents in Eq. 38 change as intracellular sodium accumulates due to the changes in sodium- and potassium reversal potentials.

From the sodium- and potassium leak considered here, potassium leak is especially sensitive to ionic concentration changes, as extracellular potassium is generally very low, and only a small amount of extracellular potassium accumulation greatly affects its reversal potential (55). We therefore here focus on the effect of potassium leakage on the effective adaptation variable, and assume that the effect of sodium leak is negligible;

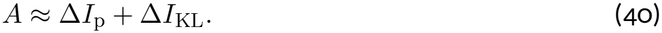

For a potassium leak current of the form

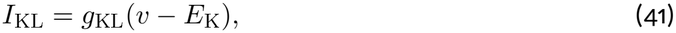

assuming that the mean membrane potential changes only weakly,

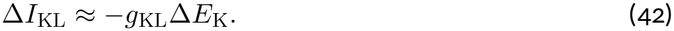

Close to the operating point (Δ[Na^+^]_in_ ≈ 0), *E*_K_ and *I*_p_ can be related through their common dependence on intracellular sodium,

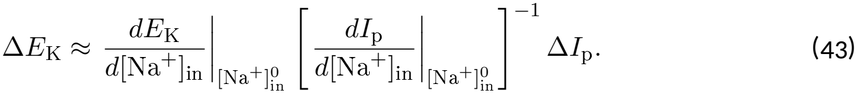

where, using the concentration relations from (19),

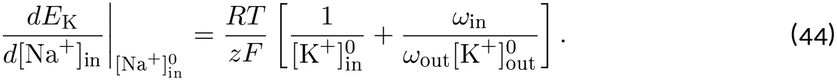

Defining

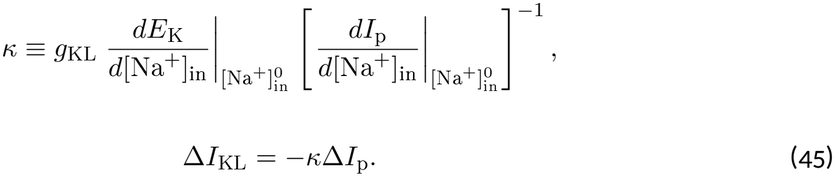

The effective adaptation current becomes

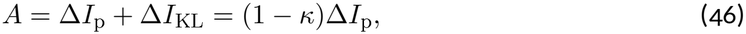

and therefore, according to Eq. 8,

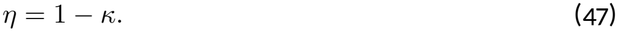

Calculating *η* based on the values in the adapted Traub-Miles model (see Methods 6.2) with the non-specific leak term decomposed in sodium and potassium leak, for example, gives *η* ≈ 0.8.

### 7.3 Effective SFA time constant approximation

Our framework yields an approximation of the intrinsic time scale of the adaptation variable, 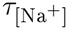 (Eq. 3). The effective SFA that can be observed experimentally, however, differs from this adaptation-variable time constant, due to the relatively rapid adjustment of its steady state (Eq. 9). We can approximate the effective adaptation time constant, *τ*_*f*_ , by deriving a relaxation function for *f* , using the linearized *f* –*I* curve as described by Eq. 13.

First, we obtain a relaxation function for the pump current by rewriting Eq. 3 using Eqs. 2, 5, and the chain rule,

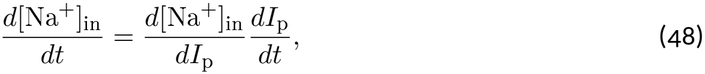

so that

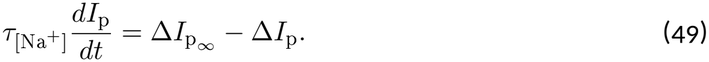

We then use the chain rule to express the pump current time derivative as a function of the firing rate time derivative, and plug in the firing-rate derivative of Eq. 13,

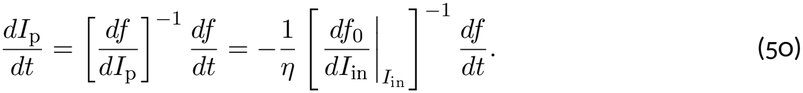

We then express 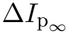 as a function of the firing rate, by using Eq. 10;

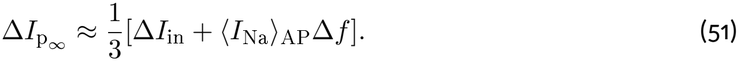

We furthermore express Δ*I*_p_ as a function of the firing rate, by rewriting Eq. 13,

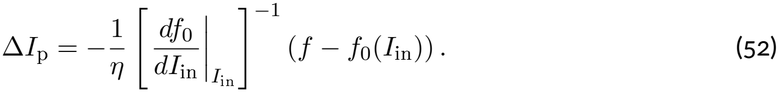

Then, we plug Eqs. 50–52 in Eq. 49, and plug in ratio *β* as defined by Eq. 14 to obtain the SFA relaxation function with corresponding time constant, *τ*_*f*_ :

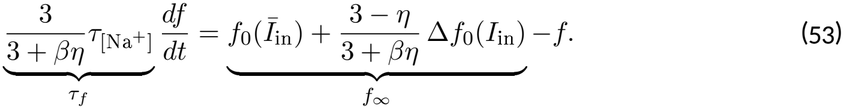

### 7.4 Parameter inference from current-clamp experiments

In current-clamp experiments, current is directly injected into the soma, which we assume to not carry sodium ions as via synaptic inputs. The steady-state pump current is therefore not expected to depend on the injected current (unlike Eq. 10) so that

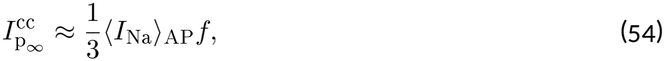

and the SFA index observed in such experiments is therefore assumed to underrepresent its in-vivo counterpart. Repeating the linearized derivation of Eq. 18 without the synaptic term gives 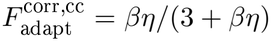, so in-vivo adaptation exceeds its current-clamp counterpart by the factor (1 + *β*)*/β* = 1 + 1*/β*.

#### 7.4.1 Energetic demand

At steady state, energetic supply exactly matches energetic demand, meaning that the sodium ions that are replaced through pumping exactly equal the AP-induced sodium-ion displacement (Eq. 54). The energetic demand of AP firing, i.e. the amount of pumping needed to cancel one AP can be approximated from pump-induced SFA as follows:

Solving Eq. 8 to infer the scaled pump-current deviation from a given firing frequency, *f* , and constant input, *I*_in_, gives

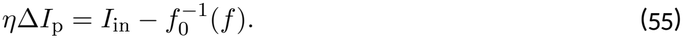

The steady-state scaled spike-averaged pump current, which directly reflects sodium influx per spike (Eq. 54) then follows as

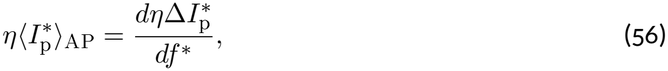

where 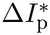 is solved for steady-state firing frequency *f* ^*\**^. Note that due to prefactor *η*, energetic demand will be slightly underestimated in this manner to a degree that mainly depends on potassium leak (see Appendix 7.2).

#### 7.4.2 Adaptation time constant

The time constant of the adaptation variable, which, in the case of Na^+^/K^+^-pump-induced SFA is the intracellular sodium concentration (Eq. 3) differs from the SFA time constant, as the steady-state value of the adaptation variable decreases with firing frequency (5). The SFA time constant observed in current-clamp experiments can therefore not directly be used to infer the cellular properties that determine the adaptation time constant (Eq. 3). It is however possible to infer the adaptation time constant from SFA behavior and inference of its pump-current driver as follows:

Solving Eq. 49 for the sodium concentration time constant gives

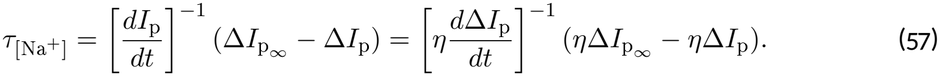

The pump-current deviation at a given firing frequency is defined by Eq. 55. The steady-state pump-current deviation, 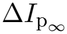 , can be derived by mapping an equivalent input assuming the firing frequency is at steady state;

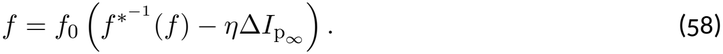

Solving for the steady-state pump current deviation gives

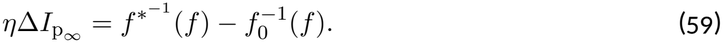

As *η* cancels out in the time-constant estimate (Eq. 57), the pump time-constant can be inferred without a leak-based error term.

